# Egocentric Navigation Induces Square Grids: A Computational Account of Distortions in Grid Cells through Reference Frames

**DOI:** 10.64898/2026.12.15.773922

**Authors:** Atri Ghosh, Alexander Eperon, Federica Sigismondi, William T. Redman, Roberto Bottini

## Abstract

Grid cells typically represent allocentric space through regular hexagonal activity patterns, yet grid deformations remain poorly understood. Grid-like signals in the human medial entorhinal cortex sometimes exhibit square symmetry, which we hypothesize reflects an egocentric frame of reference (FoR). Using path-integrating recurrent neural networks, we show that changing FoR alone, with architecture and hyperparameters fixed, induces distinct grid representations. Networks trained in egocentric FoR (EgoNet) develop more square grid units, whereas networks trained in allocentric FoR (AlloNet) develop more hexagonal grids. Lesioning the strongest square or hexagonal grid units preferentially impairs path-integration in EgoNet or AlloNet, respectively. Square grids also align with environmental axes, consistent with experimental observations. Preliminary rodent data support our predictions - in darkness (versus light) grid structure shifts from hexagonal toward square, with similar axis-aligned square grids. We provide experimentally testable predictions and a new perspective on the grid cell system through the lens of reference frames.

## 1 Introduction

Spatial or conceptual navigation relies on two primary reference frames: allocentric and egocentric (Bottini & Doeller, 2020; Burgess, 2006; Klatzky, 1998; Long et al., 2025). While an allocentric frame of reference (FoR) encodes positions and trajectories independently of the observer’s point of view, an egocentric FoR defines these spatial variables relative to the agent’s vantage point. Most prior work has privileged allocentric navigation, often viewing egocentric navigational representations as online, short-term, transient inputs (O’Keefe & Nadel, 1978; Byrne et al., 2007) that are transformed into allocentric codes through dedicated neural circuitry. This transformation has been attributed in part to the retrosplenial-parietal network (Alexander and Nitz, 2015; Bicanski and Burgess, 2016; Bicanski and Burgess, 2018; Burgess et al., 2001; Byrne et al., 2007; Snyder et al., 1998; Wilber et al., 2014), which is thought to mediate alignment between self-centered and world-centered reference frames.

At the core of the allocentric framework are grid cells, primarily located in the medial entorhinal cortex (mEC), presubiculum, and parasubiculum (Hafting et al., 2005; Sargolini et al., 2006; Boccara et al., 2010). Characterized by consistent, hexagonally arranged firing fields that tessellate the environment at 60° intervals, these cells are organized into discrete anatomical modules (Stensola et al., 2012) based on their spatial scale or spacing (the distance between individual grid fields of activity; Hafting et al., 2005). While grid cells in the same module share the same spacing and orientation (tilt angle of the grid) and differ only in their phase (locations of the grid vertices; Moser et al., 2014a), populations of grid cells across the different modules have different grid orientations (Stensola et al., 2012; Moser et al., 2014b) enabling them to collectively tile the entire environment (Hafting et al., 2005). Notably, grid firing patterns of these cells are usually preserved across environments (Moser et al., 2014b), undergoing translational (Marozzi et al., 2015), scaling (Barry et al., 2012), or rotational (Fyhn et al., 2007) realignments, leading to the proposal that these cells are instrumental in providing an internal map of the external world (Moser et al., 2008a).

First identified in rodents, and subsequently discovered in other mammals (bats - Yartsev et al., 2011; monkeys - Killian et al., 2012), including humans (Jacobs et al., 2013), grid cells have been theorized to enable path-integration by integrating self-motion cues to track and update position (Burak & Fiete, 2009; Hafting et al., 2005; McNaughton et al., 1996; Moser et al., 2014a; Samsonovich & McNaughton, 1997; Sharp, 1999; Winter et al., 2015). This updating is implemented through velocity-dependent translations of grid firing fields, enabling continuous position tracking via internal coordinate transformations, even without external sensory input.

The anatomical location of the entorhinal cortex in the human brain poses significant challenges for electrophysiological recordings. Therefore, technical constraints often necessitate proxy measures like high-resolution fMRI, which has revealed a hexadirectional BOLD signal in the entorhinal cortex that fluctuates with 60° periodicity during both virtual (Doeller et al., 2010) and conceptual navigation (Constantinescu et al., 2016). This hexadirectional signal has been replicated across multiple studies (Horner et al., 2016; Kunz et al., 2015; Nau et al., 2018; Park et al., 2021; Viganò et al., 2023; Viganò & Piazza, 2020), serving as a signature of the grid cell population activity in the human brain. This proxy signal is further corroborated by direct cellular evidence from human intracranial electrophysiological recordings, which have isolated individual grid cells (Jacobs et al., 2013).

While grid cells were traditionally viewed as a rigid metric of space (Hafting et al., 2005), emerging evidence (Hägglund et al., 2019; Krupic et al., 2018; Ginosar et al., 2023; Stensola et al., 2015) suggest that their firing patterns can systematically deviate from the canonical hexagonal symmetry. These systematic deviations, collectively termed deformations, suggest that grid-scale representations may not be hard-wired but are instead dynamically modulated by input conditions.

These deformations have been found to be modulated by environmental geometry (Krupic et al., 2015; Stensola et al., 2015; Derdikman et al., 2009), rewards (Boccara et al., 2019; Butler et al., 2019), valence (Sanguinetti-Scheck & Brecht, 2020) and task structures - including lighting conditions (Waaga et al., 2022, Chen et al., 2016) or the specific navigational framework employed (Moon et al., 2022; Peng et al., 2025; Wagner et al., 2023). Recent studies demonstrate that environmental boundaries ”exert a force” that deforms these grids (Hägglund et al., 2019; Krupic et al., 2018; Ginosar et al., 2023). Theorized to minimize path-integration errors (Cooper et al., 2001a; Hardcastle et al., 2015; Hayman & Burgess, 2015), grid axes often anchor to boundaries and a shift of such boundaries can influence the grid patterns observed. In large or fragmented spaces, such as mazes, the global hexagonal pattern can disintegrate into local patterns or reset between ”chunks” of the environment (Derdikman et al., 2009). These local patterns have a high degree of correlation with alternate arms of the maze (where the travel direction was the same) and look like a square pattern across the whole environment. Notably, fMRI studies in humans have also shown that while 6-fold hexagonal symmetry persists in open fields, it shifts to a 4-fold (square) pattern in maze environments (He and Brown, 2019).

A 4-fold or square grid-like pattern has been reported in other fMRI studies, under some conditions that are seemingly independent of the geometry of the environment. For example, Wagner et al. (2023) found a significant 4-fold pattern in experimental conditions where participants retraced and navigated the path previously shown by a demonstrator (in an open arena) and not in the condition where the participants passively observed the demonstrators navigate, which showed a significant 6-fold pattern. In an imagined navigation task in a clock-like environment, Sigismondi et al. (2024) noted a reduced 6-fold signal in early blind individuals and found a significantly higher 4-fold signal in them as compared to sighted controls. In this case, the authors speculated that the square signal could be due to the adoption of a predominantly egocentric FoR by the blind participants during the task. Indeed, blind people are more likely to adopt an egocentric FoR during everyday navigation compared to sighted people (Pasqualotto et al., 2013; Iachini et al., 2014), and when asked in a survey about their navigational strategy during the imagined clock task, blind participants predominantly reported egocentric (route-based) strategies, whereas sighted people mostly relied on allocentric strategies (birds-eye view). Consistent with the well-documented contribution of the parietal cortex in egocentric spatial coding during navigation (Byrne et al., 2007; Dutriaux et al., 2024; Schindler & Bartels, 2013; Spiers & Maguire, 2007), the strength of the 4-fold signal in blind people was positively correlated with the activity of the parietal cortex during the task. This idea that grid deformation can be induced by the adoption of an egocentric FoR is indeed compatible with the results of Wagner et al. (2023), and with another study showing that self-centered (or bodily-aware) spatial navigation drastically reduces hexagonal grid-like coding in the entorhinal cortex (Moon et al. 2022). Nevertheless, the hypothesis that changes in reference frames can modulate the organization of grid-cell firing fields and, specifically, that egocentric navigation induces the emergence of square grid like firing patterns, has not been investigated.

In this work, we test this hypothesis through computational modelling of a path-integration task. We use the recurrent neural network (RNN) model of grid cell formation proposed by Sorscher et al. (2023), which reflects the anatomical and functional organization of hippocampal-entorhinal circuits.

The model, like the entorhinal cortex, receives speed and heading direction inputs and produces place cell-like outputs (Sargolini et al., 2006; Moser et al., 2014a). This recurrent model architecture is consistent with experimental evidence of recurrent connectivity among grid cells (Couey et al., 2013; Zutshi et al., 2018). In addition, normative RNN models generate not only grid cells of various scales and orientations, but also other functional cell classes found within the mEC (Banino et al., 2018, Cueva & Wei, 2018) and match various properties of mEC electrophysiological recordings (Nayebi et al., 2021; Redman et al., 2025). While the biological plausibility of these models remains heavily debated (Schaeffer et al., 2022; a subsequent reply by Sorscher et al., 2022), we note that our work delivers testable predictions that enable a direct and unbiased probe of model validity.

We train two RNN models with the same architecture, but different inputs: one based on the allocentric navigational FoR (which we refer to as “AlloNet”), and the other based on an egocentric navigational FoR (“EgoNet”). Strikingly, the FoR alone was sufficient to produce systematic differences in emergent unit populations. A shift to an egocentric navigational reference frame leads to the development of more square grid units and a reduction in hexagonal grid units. Ablation simulations show that hexagonal grid units are more crucial for allocentric than egocentric navigation. In contrast, square grid units were more important for egocentric navigation than for allocentric. We also confirm the emergence of square grid cells in biological data by re-analyzing rodent single neuron recordings and considering navigation in dark and light as proxies for “more egocentric” and “more allocentric” navigation respectively. Moreover, square grid units preferentially aligned with the environmental axes in both AlloNet and EgoNet, consistent with previous fMRI findings of 4-fold grid-like coding (Sigismondi et al., 2024), while exhibiting larger grid spacing in AlloNet than in EgoNet. Both the orientation alignment and spacing differences were also observed in the rodent dataset. Our findings suggest that grid cell deformations can be understood through the lens of navigational reference frames, providing a unifying account of prior empirical results and offering concrete, testable predictions for future research.

## 2 Results

### 2.1 Path-integration with egocentric or allocentric inputs: EgoNet versus AlloNet

To test our hypothesis that a change in the frame of reference (FoR) can induce changes in grid structure, we adapted an allocentric path-integration RNN model (AlloNet) (Sorscher et al., 2023) to allow for egocentric inputs (EgoNet). In particular, AlloNet is trained to take inputs in the form of (*v_t_*, θ*_t_*), where *v_t_* is the speed and θ*_t_* is the allocentric orientation (angle relative to a fixed reference) at time-step *t*, and output a place code *p̂_t_* that approximates the ground truth place code *p_t_* (see Methods, Fig. 1 A, C, D). In this way, AlloNet learns to perform path-integration by taking “self”-movement information and continually updating an estimate of its position. To adapt this framework to an egocentric FoR, we simply provide the network with inputs (*v_t_*, **φ_*t*_** ), where **φ_*t*_** is the change in angular orientation **φ**_*t*_ = θ_*t*_ − θ_*t*−1_ (Fig. 1B). Thus, unlike AlloNet where the movement vector is given in terms of a fixed reference frame, EgoNet is trained to path-integrate with a reference frame that is dependent on the current movement direction, making the inputs egocentric. To ensure a fair comparison between the spatial representations that are learned by AlloNet and EgoNet, we set all hyper-parameters to be the same (see Methods; Table 1). Because **φ**_*t*_ requires θ_*t*−1_, we add one additional set of projection weights to EgoNet to enable the model to “know” its initial angular orientation (see Methods). Therefore, we additionally add this extra set of projection weights to AlloNet so that all the architectural details are the same between the two models (see Methods; Table 1).

Training AlloNet and EgoNet on trajectories of the same length for 50 epochs, we find that both models learn to path-integrate with high accuracy (Fig. 1D; AlloNet mean decoding error: 0.044m; EgoNet mean decoding error: 0.056m; mean difference: 11.9 mm; two-sided Welch’s independent-samples t-test, t_10.92_ = -39.66, p = 3.73 × 10^-13^; n = 10; although significant, the absolute difference in the decoding error is very low compared to the environment size: 2.2m x 2.2m; In this paper, for all statistical tests, a significance threshold of p<0.05 was used). However, we find that EgoNet takes considerably longer to achieve low decoding error (Fig. 1D; AlloNet mean number of training epochs to reach < 0.1m decoding accuracy: 25; EgoNet mean number of training epochs to reach < 0.1m decoding accuracy: 40; this possibly affects the mean decoding error performance as EgoNet gets less epochs to train in its asymptotic performance regime), consistent with the fact that an egocentric FoR - which is continually changing with respect to the fixed reference used by the place code - makes path-integration more challenging.

**Figure 1:**
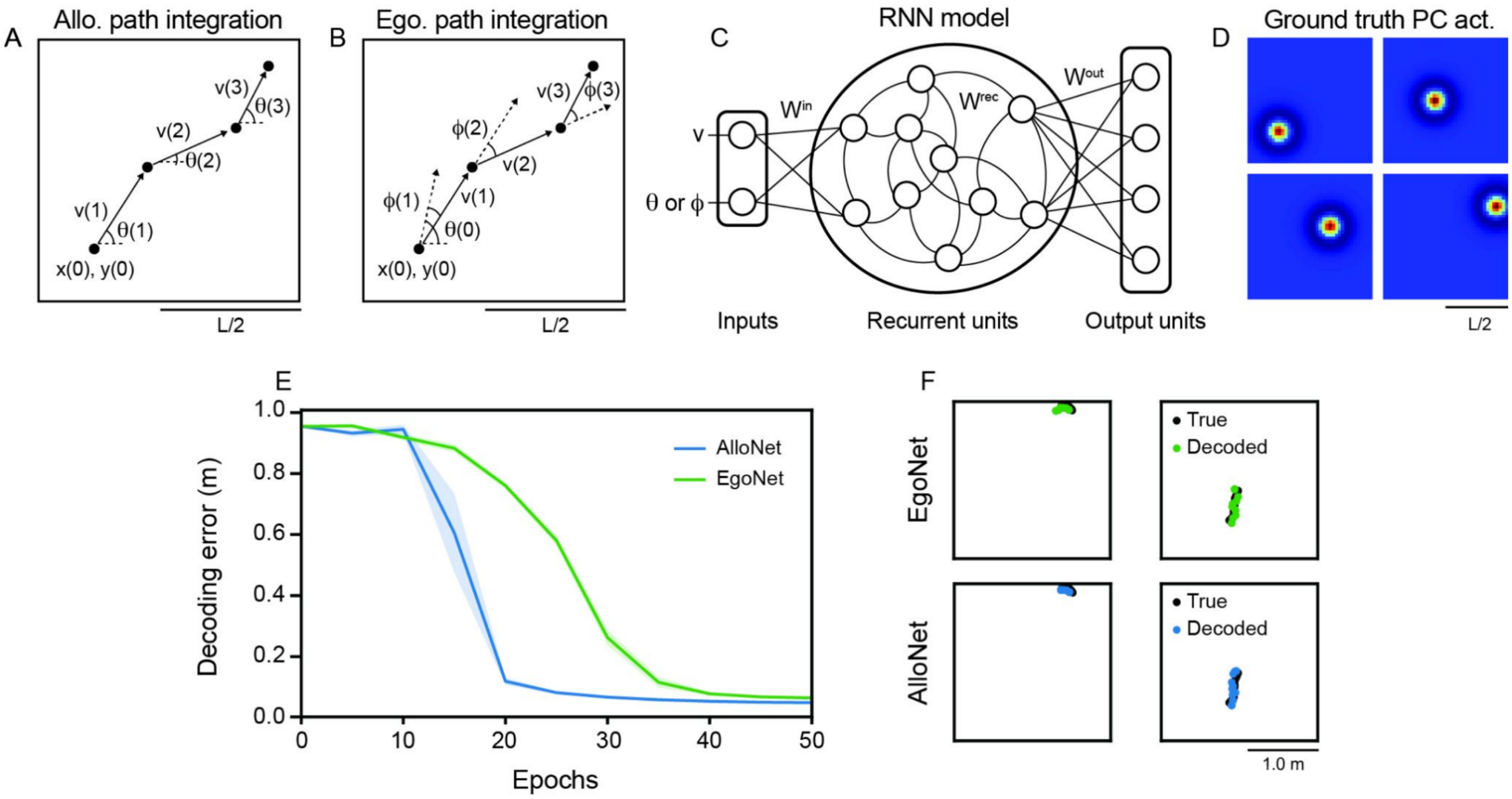
Both RNNs, despite having different types of inputs (allocentric vs. egocentric) successfully path-integrate. **(A)** Schematic illustration of the allocentric path-integration task. The inputs to AlloNet are speed (v) and allocentric orientation (θ). **(B)** Schematic illustration of the egocentric path-integration task. The inputs to the EgoNet are speed (v) and turn angle from the current heading direction (**φ**). **(C)** Schematic of RNN model for both AlloNet and EgoNet (same architecture). **(D)** Place cell-like activations are the outputs for both models. **(E)** Decoding error (y-axis) as a function of training epochs (x-axis) in AlloNet and EgoNet. Both the networks achieve low error, demonstrating they learn to path-integrate. AlloNet learns the task faster. **(F)** True position vs decoded position (see Methods for information on how position is decoded) for two example trajectories.

### 2.2 EgoNet develops more square grid coding units than AlloNet

Both networks developed hidden units with both hexagonal and square patterns of activation akin to grid cells observed in the mEC (Fig. 2A). The strength of the grid coding was quantified using the standard grid score metric (see Methods; Sargolini et al., 2006). Traditionally, the grid score has been used to measure the amount of 6-fold symmetry, assigning high score to units whose spatial autocorrelation (SAC) exhibits peaks separated by 60°. We refer to such an approach as grid score 60 (GS60). The grid score metric can also be used to measure the amount of 4-fold symmetry, assigning high score to units whose spatial autocorrelation (SAC) exhibits peaks separated by 90°. We refer to such an approach as grid score 90 (GS90). We use both of these metrics to quantitatively probe the extent to which hexagonal and square structure emerges in AlloNet and EgoNet.

**Figure 2:**
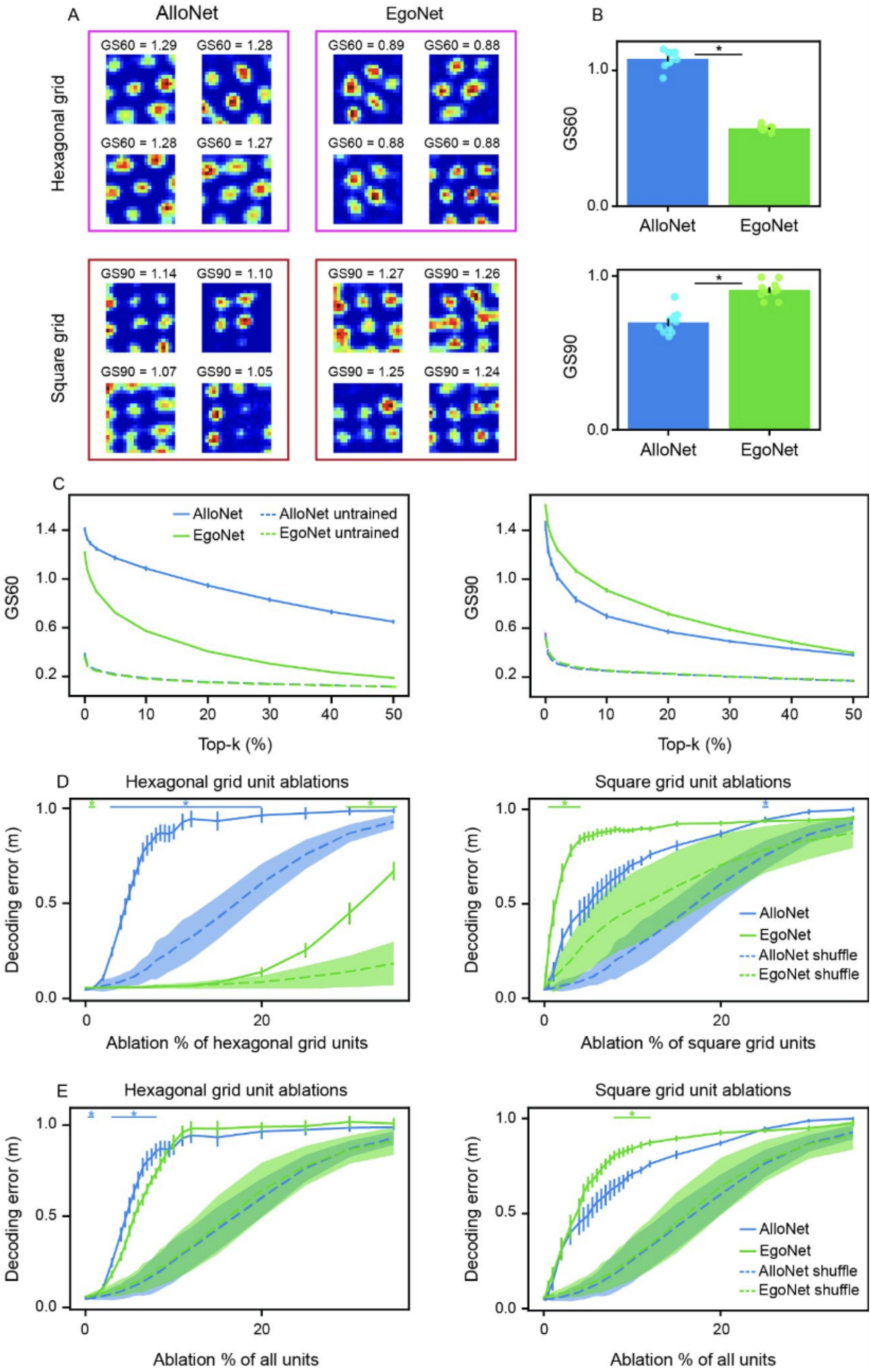
AlloNet and EgoNet develop differences in hexagonal and square grid units. **(A)** Both AlloNet (left) and EgoNet (right) develop hexagonal (top) and square (bottom) grid units . Examples show four units chosen with largest GS60 and GS90 scores. **(B)** The average grid scores (top: GS60; bottom: GS90) of AlloNet and EgoNet, for the top 10% of the distributions. Individual points represent independently trained models. Error bars represent standard error of the mean across all 10 models. **(C)** Average grid scores for the top k% of cells (left: GS60; right: GS90) for trained and untrained (null or noise model) versions of AlloNet and EgoNet. (See Methods for cell selection and scoring criteria). **(D)** Performance after lesioning (or ablating) hexagonal grid units (left) or square grid units (right) in AlloNet and EgoNet through an absolute allocentric top k percentile gridness score threshold. Dotted lines represent performance after lesioning the same respective count-matched number of random units (shuffled 10 times). **(E)** Performance after lesioning (or ablating) hexagonal grid units (left) or square grid units (right) in AlloNet and EgoNet through an absolute number of top k percentages of units. Dotted lines represent performance after lesioning the same percentage of random units (shuffled 10 times). ‘*’ represents sampled cutoffs where targeted-random decoding error differs between AlloNet and EgoNet (Benjamini-Hochberg-adjusted p<0.05 across 78 pointwise tests per lesion).

Grid cells are typically characterized by setting an absolute threshold (Solstad et al., 2008) or in other cases, by setting a cut-off above 95% of the shuffled gridness score distributions of a null model (Banino et al., 2018). Since the quantification of the number of classified grid units is dependent on setting a particular grid score threshold, we decided to evaluate the grid scores, as opposed to the number of grid units, produced across the two networks. Hence, we took the top 10% of GS60 and GS90 produced across 10 runs of these two networks. AlloNet developed stronger hexagonal grid units than EgoNet (AlloNet mean top 10% GS60: 1.085; EgoNet mean top 10% GS60: 0.572; Fig 2B top) whereas EgoNet developed stronger square units (AlloNet mean top 10% GS90: 0.698; EgoNet mean top 10% GS90: 0.909; Fig. 2B bottom) resulting in a significant model x grid type interaction (F_1,18_=245.27, P<0.001, ω^2^=0.912; repeated-measures ANOVA). The differences observed are also sustained when considering other choices of percentile to use as threshold (up to the top 40% of the units; Fig. 2C). If evaluated solely through a high threshold, AlloNet develops more hexagonal grid units than square grid units, whereas EgoNet develops more square grid units (Supplementary, Fig. S1B). We also observe a difference in the directionally tuned units (akin to head direction cells) in the two networks (Supplementary, Fig S3B).

To investigate whether grid and square units arise from task-specific training, we compared the grid representations learned by AlloNet and EgoNet against untrained, randomly initialized versions of both networks serving as null (or noise) models. As shown in Fig. 2C, untrained versions of both networks exhibited no differences in GS60 or GS90 or among each other, and exhibited much lower top 10% scores. Therefore, distinct representations in the two networks emerged only following training, driven by the specific input types and task requirements of each network. These results demonstrate that changing the frame of reference is sufficient to induce changes in the grid cell-like representations in the two networks.

### 2.3 EgoNet relies on square cells to path-integrate

The difference in grid structure between AlloNet and EgoNet could be due to specific differences in training and does not *a priori* imply that the two networks are doing their respective path-integration in a functionally different manner. Therefore, to test the functionality of the grid units in the two networks, we lesion the units with the strongest GS60 and GS90 from both the models and compare the resulting decoding error to the lesioning of random units from the networks (shuffled 10 times). While the number of hexagonal and square grid units may differ across AlloNet and EgoNet, the networks may be equally sensitive to the proportion of units in each functional class. In such a case, the effects of ablating the nodes may not only depend on the gridness score threshold used for selecting those nodes, but also on the absolute number of such nodes lesioned from each of the networks. Thus, we lesion in two different ways: first by identifying units that had sufficiently large GS60 and GS90 scores and ablating the same percentage of those thresholded hexagonal and square grid units, and second by sorting units based on their GS60 and GS90 scores and ablating the same absolute number of units from both the networks. In both cases, we compared the effects to the respective absolute number of random ablation controls.

To compare lesion effects under a common grid-score criterion (Fig. 2D), we derive GS60 and GS90 thresholds from the top k percentiles of the AlloNet score distributions and targeted units exceeding the corresponding threshold in each network. Each targeted lesion was compared with random lesions removing the same number of units from that network. Across the sampled 0-35% top k percentile reference window, GS60 lesions produced a larger targeted - random decoding error effect in AlloNet than in EgoNet (normalized AUC contrast, AlloNet - EgoNet: 0.226 m, 95% bootstrap CI, 0.167-0.285 m; Holm-adjusted p = 0.00045). The corresponding GS90 lesioning was less dependent on the network type (AlloNet - EgoNet: -0.014 m, 95% bootstrap CI, -0.064 to 0.049 m; Holm-adjusted p = 0.585), with differences between GS60 and GS90 lesions dependent on the network type (interaction: 0.240 m; Holm-adjusted p = 0.0027; two-sided bootstrap tests across 10 shared-cutoff blocks). Pointwise comparisons revealed cutoff-dependent reversals: GS60 effects were larger in AlloNet at every sampled reference cutoff from 2% to 20%, but larger in EgoNet at 30% and 35%. GS90 effects were larger in EgoNet at the five sampled cutoffs from 0.5% to 4%, but larger in AlloNet at 25% (two-sided one-sample t-tests on block differences; Benjamini-Hochberg adjusted p < 0.05). Thus, a common score criterion revealed greater GS60 lesion sensitivity in AlloNet, while GS90 targeting preferentially impaired EgoNet at low reference cutoffs (0.5-4%).

To distinguish differences in ablated model performance that were due to the sensitivity to the removal of a specific class of units, opposed to a sensitivity to the number of units targeted, we selected the same percentage of the highest-scoring units (hence, count-matched) from each network, ranking units independently by GS60 or GS90 (Fig. 2E). Each targeted lesion was compared with random lesions of equal number within the same network. GS60 targeting produced a larger targeted - random decoding error effect in AlloNet than in EgoNet at 0.5%, 3%, and every sampled lesion percentage from 4% to 8%. Conversely, GS90 targeting produced a larger effect in EgoNet at every sampled lesion percentage from 8% to 12% (two-sided Welch t-tests across 10 independently trained networks per condition; Benjamini-Hochberg correction across 26 × 3 tests, adjusted p < 0.05). These results are consistent with the previous ablation analysis and identify distinct ranges of matched lesion size over which GS60 and GS90 lesioning differentially affected the two networks, with square grid unit lesioning preferentially affecting EgoNet while hexagonal grid unit lesioning preferentially affecting AlloNet across several lesioning percentages.

To further understand whether square grid units emerge due to the specific demands of egocentric path-integration, or instead are due to a bias in training dynamics, we took the trained EgoNets, froze their recurrent weights, and applied them to the allocentric path-integration task, “fine-tuning” the input and output weights for 5 epochs. We found that these networks, with their recurrent weights fixed, are not able to learn the allocentric task to high performance (Fig. 3A). The same is true for transferring AlloNet to the egocentric task, although we find that EgoNet is more capable of adapting to the allocentric task than AlloNet is at adapting to the egocentric task (Fig. 3A-C; AlloNet: 0.137 ± 0.002 m; EgoNet: 0.067 ± 0.003 m, mean ± s.d.; mean difference = 0.070 m, 95% CI [0.068, 0.072]; Welch’s t(15.86) = 69.04, p = 4.32 × 10^-21^; n = 10 runs per model). Cross-task fine-tuning increased decoding error relative to each model’s original own-task performance in both AlloNet (0.044 to 0.137 m; paired t(9) = 182.06, Holm-adjusted p = 9.26 × 10^-17^) and EgoNet (0.056 to 0.067 m; paired t(9) = 16.45, Holm-adjusted p = 5.05 × 10^-8^; n = 10 runs per model). This suggests that the difference in distribution and utility of square and grid units between AlloNet and EgoNet likely reflects a genuine difference in the needs for performing path-integration under different FoRs and is also consistent with our results from the ablations.

**Figure 3:**
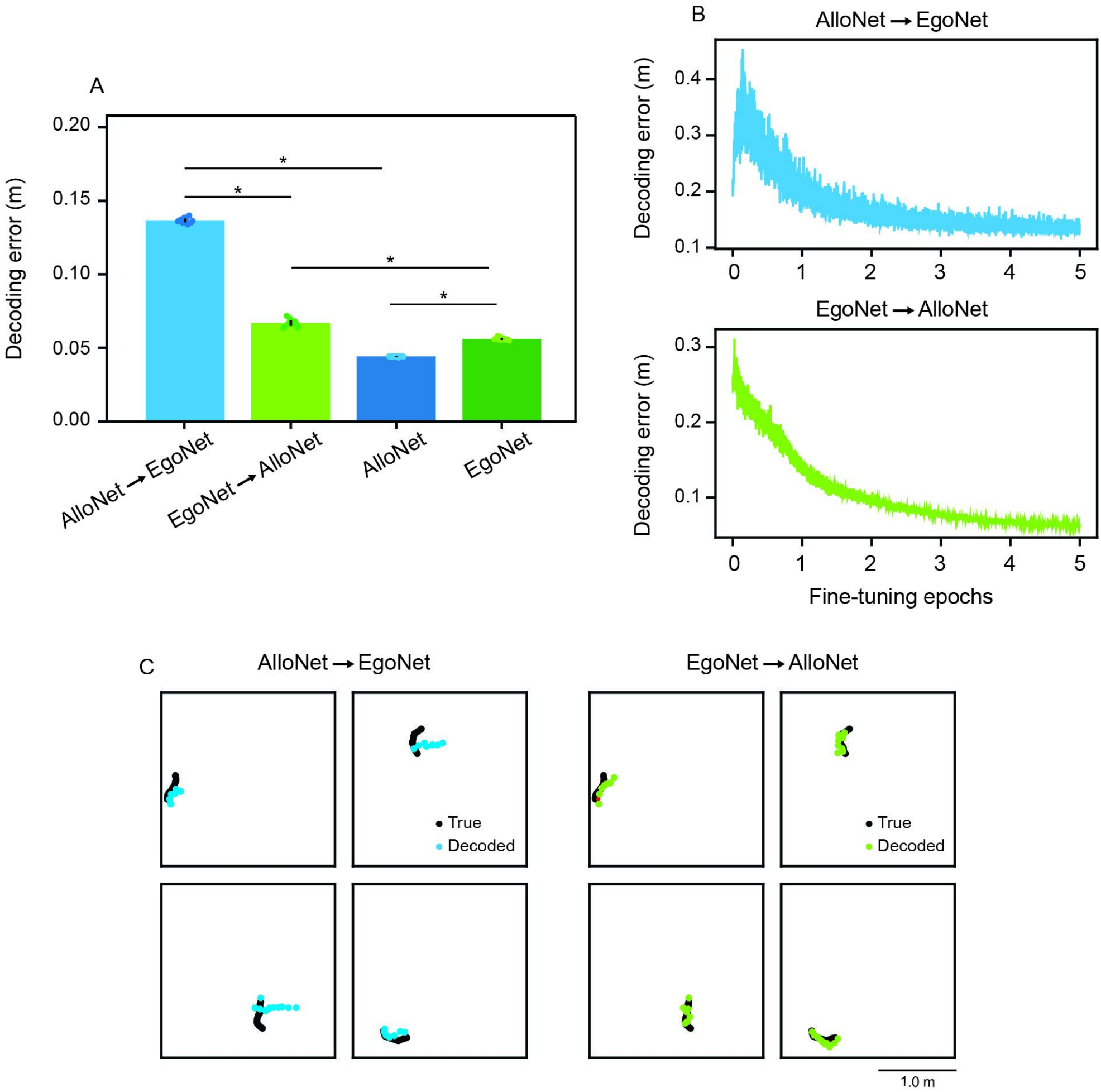
Upon cross-testing, both models perform worse than in their original task; however, EgoNet is slightly better at adapting to the allocentric task. (A) EgoNet (with frozen recurrent weights) is fine-tuned on the allocentric task while frozen AlloNet is fine-tuned on the egocentric task and their resulting performances are compared to that of the original AlloNet and EgoNet. Frozen EgoNet performs better than frozen AlloNet. Error bars indicate standard deviation across runs. (B) Decoding error (y-axis) of the frozen networks against the fine-tuning epochs (top: Frozen AlloNet on egocentric task; bottom: frozen EgoNet on allocentric task). (C) True position vs decoded position from the fine-tuned networks (left: Frozen AlloNet on egocentric task; right: frozen EgoNet on allocentric task).

Collectively, these results suggest that the increase in square grid representations we find in EgoNet is not merely “decorative”, but is related to the computations performed by the network to path-integrate with egocentric inputs.

### 2.4 Evidence of square grid cells in rodents induced by changing FoR

Our results from Sec. 2.3 make an important prediction for neurophysiology. Namely, when navigating with an egocentric FoR, square grid cells are functionally more useful for path-integration than hexagonal grid cells. Thus, we should expect to see grid distortions in the form of square grid fields in experiments where an egocentric FoR is in use.

To empirically validate our model’s predictions, we analyze a dataset of electrophysiological mEC recordings from Chen et al. (2016). We contrast navigation in light versus dark environments in mice, hypothesizing that navigation in darkness may rely more heavily on egocentric cues, which should manifest as an increased prevalence of square grid cells. We note, however, that the exact extent to which egocentric versus allocentric navigational strategies are used cannot be directly measured from this experimental paradigm (as the authors pre-select hexagonal grid cells for recording location), making it an approximate test. Analyzing the neuronal recordings in the square arena from the mEC of the mice, we find a higher average GS90 for the mEC population in the dark condition as compared to the light condition (Mean GS90 dark: 0.328; Mean GS90 light: -0.008; Dark-Light mean difference = 0.336, z = 8.36, p = 6.2 × 10^-17^; Fig. 4B bottom). Conversely, we found a higher average GS60 in the light condition (Mean GS60 in light: 0.598; Mean GS60 in dark: -0.090; Light-Dark mean difference = 0.688, z = 17.12, p = 1.0 × 10^-65^; Fig. 4B top), as compared to the dark condition - a finding consistent with the original report of the authors and our predictions. Thus, here we find an effect of lighting condition on the grid cell type (significant; Grid × Condition: β = 1.024, z = 18.02, p = 1.4 × 10^-72^; linear mixed-effects model, Grid × Condition with cell identity as a random intercept). Example hexagonal grid cells and square cells found in the mice are shown in Fig. 4A.

**Figure 4:**
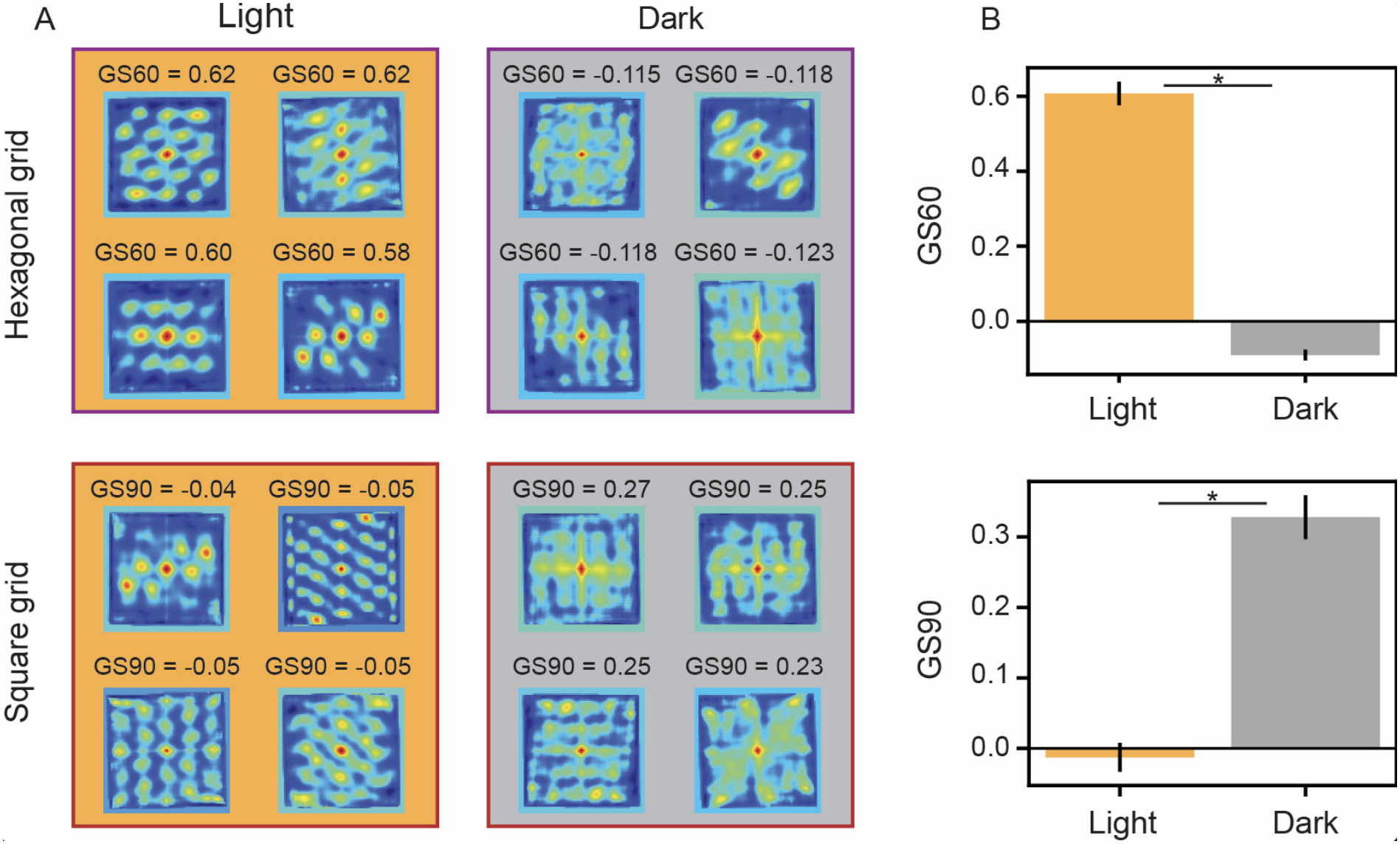
Increased GS90 scores during navigation in the dark is present in experimentally recorded rodent mEC data. **(A)** Representative examples (spatial autocorrelograms) of identified hexagonal grid cells (top) and square cells (bottom) in the dataset are shown for mice navigating in the light (left) and dark (right) conditions. Here, navigation in light and dark conditions are taken to be analogous to allocentric and egocentric navigation. **(B)** Average hexagonal (GS60; top) and square (GS90; bottom) grid scores for cells recorded in light and dark. Error bars represent standard error of the mean.

Given that this dataset also comprised of recordings in circular arenas and to test if the results observed in Sec 2.3 can also be replicated in a circular arena (and thus, not dependent on the shape or structure of the environment) we trained both AlloNet and EgoNet (10 runs each) in a circular environment. Consistent with our analysis of the empirical recordings in circular environments from Chen et al. (2016), EgoNet exhibited enhanced square grid units even within the circular arena (Supplementary Fig S2B) - thus, replicating our primary finding. However, we note that the effect was attenuated in the circular environment than in the square environment, as was also the case in vivo. Thus, we find that a prediction of our modelling has support in neural data, further demonstrating the potential for AlloNet and EgoNet to recapitulate changes in navigational representations observed in rodents.

### 2.5 Differences in grid orientation and spacing distributions of AlloNet and EgoNet

We next compared the orientation and spacing distributions among the grid units developed (grid score threshold >0.3). Across 10 independently trained models per network type, AlloNet and EgoNet exhibited no significant difference in orientation or spacing distributions for hexagonal grid units (Fig. 5A-B). In both networks, hexagonal grid orientations were broadly distributed across the 60° rotational space (consistent with results from Redman et al. 2025), with no significant differences between networks (Kuiper V = 0.198, p = 0.0696; Monte Carlo whole-seed permutation test). Similarly, hexagonal grid spacing distributions showed no significant difference between the two networks, peaking around 0.8 units, with no significant difference between models (Kolmogorov-Smirnov D = 0.095, p = 0.1510; whole-seed permutation test).

**Figure 5:**
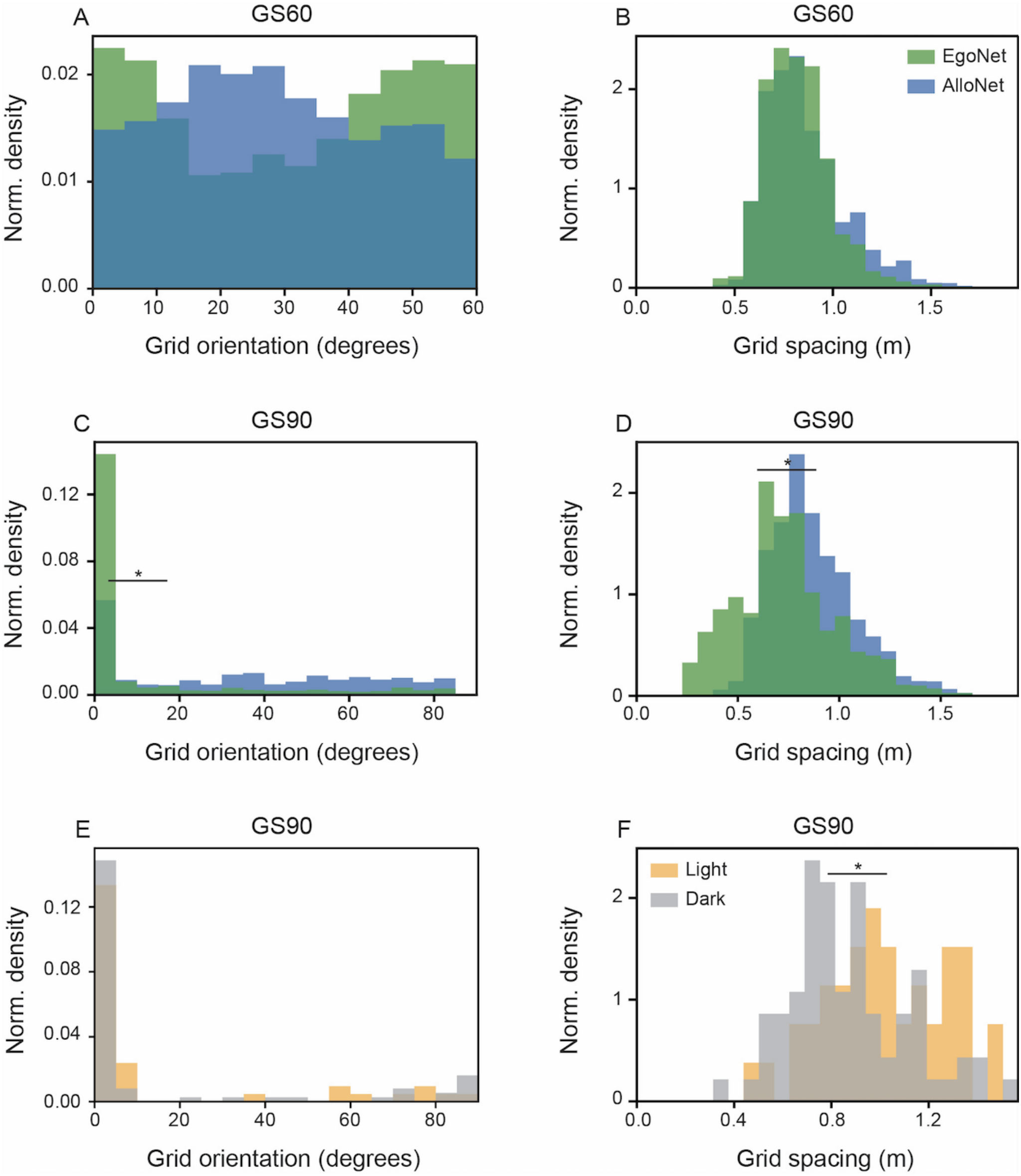
EgoNet square grid units show more alignment to the environmental axes and smaller spacings. **(A)** Distribution of grid orientations for hexagonal grid units in AlloNet and EgoNet. **(B)** Distribution of grid spacings for hexagonal grid units in AlloNet and EgoNet. (**C)** Distribution of grid orientations for square grid units in AlloNet and EgoNet. **(D)** Distribution of grid spacings for square grid units in AlloNet and EgoNet. **(E)** Distribution of grid orientations for square grid cells in Light and Dark conditions observed in the Chen et al. (2016) mice neural recordings. **(F)** Distribution of grid spacings for square grid cells in Light and Dark condition observed in the Chen et al. (2016) mice neural recordings.

A different pattern emerged for square grid units (Fig. 5C-D), whose orientation distributions differed significantly between the two networks (Kuiper V = 0.437, p = 5 × 10^-5^; Monte Carlo whole-seed permutation test). In both AlloNet and EgoNet, square grid orientations showed significant alignment with the environmental axes (alignment index: EgoNet, 0.731, p = 5 × 10^-5^; AlloNet, 0.161, p = 0.005; one-sided Monte Carlo whole-seed random-rotation tests), with significantly stronger alignment in EgoNet (EgoNet-AlloNet alignment difference = 0.570, p = 5 × 10^-5^; two-sided Monte Carlo whole-seed permutation test; Supplementary Fig. S4A). Thus, unlike hexagonal grid units, square grid units preferentially aligned with the principal axes of the environment, consistent with previous human fMRI findings of 4-fold grid-like coding (He & Brown, 2019; Sigismondi et al., 2024). The two networks also differed significantly in square grid spacing (Kolmogorov-Smirnov D = 0.275, p = 5 × 10^-5^; Monte Carlo whole-seed permutation test), with AlloNet developing more widely spaced square grid units than EgoNet (AlloNet mean: 0.869; EgoNet mean: 0.739; AlloNet-EgoNet mean difference = 0.130; p = 1 × 10^-4^; two-sided Monte Carlo whole-seed permutation test, 10 independently trained models per network type).

We then investigated whether similar differences in orientation and spacing could be observed in grid cells recorded from mice in the Chen et al. dataset (Fig. 5 E-F). Consistent with the model findings, square grid orientations were significantly aligned with the environmental axes under both light (alignment index: 0.788, p = 5 × 10^-5^) and dark (alignment index: 0.859, p = 5 × 10^-5^) conditions (exploratory one-sided Monte Carlo cell-level random-rotation tests). Although alignment was numerically stronger in darkness, the difference between conditions was not statistically significant (Dark-Light alignment difference =0.071, p = 0.407; exploratory two-sided Monte Carlo cell-level permutation test). Square grid spacing, however, differed significantly between conditions (Kolmogorov-Smirnov D = 0.309, p = 0.00785; exploratory Monte Carlo cell-level permutation test), with larger mean spacing in the light than in the dark (Mean grid spacing light: 1.020; Mean grid spacing dark: 0.878; Light-Dark mean difference = 0.142; p = 0.0034; exploratory two-sided Monte Carlo cell-level permutation test). However, no significant differences were observed in square grid orientations between the conditions (Kuiper V = 0.241, p = 0.1574; exploratory Monte Carlo cell-level permutation test). By contrast, hexagonal grid cells showed no significant differences between conditions in either orientation (Kuiper V = 0.435, p = 0.8493; exploratory Monte Carlo cell-level permutation test) or spacing (Kolmogorov-Smirnov D = 0.375, p = 0.5361; exploratory Monte-Carlo cell-level permutation test), although these comparisons were limited by the dependence among cell-session recordings and the small number of hexagonal cells exceeding the gridness threshold in darkness (n = 4).

Together, these findings reveal a consistent pattern across artificial networks and biological recordings: square grid representations preferentially align with environmental axes and exhibit reduced spacing under conditions requiring greater reliance on egocentric or self-motion information. In contrast, hexagonal grid representations show relatively stable orientation and spacing distributions across conditions. These convergent observations suggest that square and hexagonal grid representations may be subject to distinct computational constraints during path-integration.

## 3 Discussion

Our findings suggest that spatial representations in neural networks (and perhaps the brain) are dynamically sculpted by the interplay of sensory inputs and task-specific constraints. By contrasting AlloNet and EgoNet, we reveal how the absence of global allocentric cues changes unit level spatial representations giving rise to different hexagonal and square unit distributions with different orientation and spacing specificities. Consistent with previous research (Banino et al. 2018; Cueva & Wei, 2018; Sorscher et al., 2023), AlloNet develops units with a characteristic hexagonal grid response pattern. Manipulating only the reference frame of the inputs (the sole distinction between AlloNet and EgoNet), we find that EgoNet promotes increased development of square grid units relative to hexagonal grid units. Our findings suggest that the emergence of square grid units is driven by the specific computational demands of egocentric navigation and is not an artifact of the geometry of the training environment, as evidenced by their robust development in circular arenas (Fig. S2). This provides a normative framework for the 4-fold pattern of activity - and concurrent disruption of the 6-fold hexagonal periodicity - observed in fMRI recordings in humans (He and Brown, 2019; Moon et al., 2022; Sigismondi et al., 2024; Wagner et al., 2023). *In silico* lesioning of square grid units disrupts path-integration, confirming their functional necessity. Furthermore, we show that allocentric path-integration depends on both square grid units and hexagonal grid units. While hexagonal cells are suited to build an isometric map of space (Schøyen et al., 2025), our findings indicate that they might operate in conjunction with square cells to support navigation.

Further support for this interpretation comes from the analysis of grid orientations and spacings. While hexagonal grid units exhibited comparable orientation and spacing distributions across AlloNet and EgoNet, square grid units showed a preferential alignment with the environmental axes in both networks (Fig 5B), consistent with previous human fMRI findings of 4-fold grid-like coding (He and Brown, 2019; Sigismondi et al., 2024). Notably, this alignment was significantly stronger in EgoNet, suggesting that egocentric path-integration may increase reliance on stable environmental reference axes. Square grid units also exhibited smaller grid spacing in EgoNet than in AlloNet (Fig 5D).

Guided by our modeling results and previous human neuroimaging studies showing 4-fold grid patterns, we re-analyzed a previously published rodent navigational dataset (Chen et al., 2016) to validate our predictions *in vivo*. In alignment with our findings that square grid units were more functionally useful for egocentric path-integration, we find increased square grid scores (GS90) while rodents navigated in dark (an operational proxy for egocentric navigation) compared to navigation in plain light (an operational proxy for allocentric navigation), where we find increased hexagonal grid scores (GS60; Fig 4B). Testing for axes-alignment and spacing distributions *in vivo*, a similar pattern emerged in the rodent recordings: square grid cells preferentially aligned with the environmental axes under both lighting conditions (Fig 5E) and exhibited significantly smaller spacing in darkness (Fig 5F). Together, these convergent findings suggest that egocentric navigational demands may selectively shape both the orientation and spatial scale of square grid representations, while leaving the corresponding properties of hexagonal grids comparatively unaffected (Fig 5A, B).

### Possible utility of square cells to path-integration

The RNN model we use for AlloNet has an inductive bias towards developing units that have spatial representations which are combinations of Fourier plane waves. This is due to the networks’ output being parametrized by place cells (Dordek et al., 2016). The number of combined Fourier plane waves can be small (2 - which yields square grid cells; 3 - which yields hexagonal grid cells) or large (which yields heterogeneous grid cells) (Sorscher et al., 2023). When a non-negativity constraint is added, the RNN develops a greater number of hexagonal grid units, although we note that square grid units still emerge (Fig. 2B). Because EgoNet shares the same architecture, output representation, and non-negativity constraints, its development of square grids is not unexpected. Rather, our central finding indicates that egocentric inputs increase the prevalence and as well as the functional importance of square grid units relative to hexagonal grid units.

Our ablation results indicate that although both hexagonal and square grids are functional to both the networks, removing square grid units impairs EgoNet’s path-integration performance more than AlloNet’s, whereas removing hexagonal units has a more detrimental effect on AlloNet’s (Fig. 2D, E). This is possibly due to the fact that square grid units are naturally driven to anchor to the environmental axes and having only egocentric inputs further utilizes such environmental axes-alignment for path-integration. In-line with this, Mathis et al. (2015) looked at the Fisher information of hexagonal and square lattices and observed that at larger support radii the square lattice structure might be better at specific interplays of tuning curves and boundary shapes. These findings suggest that the input reference frame influences which spatial representations are recruited to perform the task. They do not, however, establish that hexagonal representations are intrinsically unsuitable for egocentric path-integration. Indeed in a circular environment (Fig. S2, S6), EgoNet shows more propensity to utilize the hexagonal grid cells for path-integration (than in the square environment) - possibly due to the lack of any axial cues to anchor such square grid units to. A possible explanation concerns the additional recurrent computation required by EgoNet. Both networks must continuously update an allocentric place-code representation, but AlloNet receives movement information already expressed in the allocentric FoR. EgoNet instead receives speed and changes in heading and must retain and update an internal estimate of allocentric heading to determine the direction of each position update. We hypothesize that this requirement to integrate heading and position jointly changes the interactions among Fourier plane-wave components during learning, potentially favoring combinations of orthogonal components that generate square grids. Under this account, square representations would emerge because their associated recurrent dynamics may be more readily learned or maintained under the constraints of egocentric path-integration and the need to maintain a stable directional reference. In line with this theory, the square grid units found were preferentially aligned with the principal axes of the environment, with significantly stronger alignment in EgoNet than in AlloNet.

### Limitations

In our work, we make use of path-integrating RNNs to model how changes in FoR may affect spatial representations in mEC. The biological plausibility of these RNNs have been a matter of heavy debate (Schaeffer et al., 2022; Sorscher et al., 2022), but they are a simple and useful tool to study brain regions like the mEC whose recurrence structure (Couey et al., 2013; Zutshi et al., 2018) may at least partially be captured by the recurrent dynamics of RNN networks. In addition, our RNN models make explicit predictions on differences between hexagonal and square grid spacings and orientations, when comparing between allocentric and egocentric FoRs. We were directly motivated by these predictions to examine square grid cell orientations and spacings in mice mEC recordings.

Navigation in darkness may increase reliance on self-motion cues, but does not necessarily imply a shift from an allocentric to an egocentric frame of reference. Our reanalysis of the rodent data should therefore be regarded as exploratory. Future studies explicitly manipulating the navigational frame of reference in humans and rodents will provide a more direct test of our modeling predictions.

While we are yet to understand the mechanistic origins of square grid units as a function of egocentric input conditions and their explicit role in navigation, we hypothesize that environmental axes-alignment might be the driving force underlying such biased representations. Thus, although a full picture is missing at this stage, our modelling suggests routes to gain a more complete understanding.

### Predictions and future directions

The emergence of square grid units with egocentric input conditions and their subsequent alignment to the environmental axes are predictions that can be tested directly with appropriate egocentric and allocentric task structures. Explicit FoR switches, as per our predictions, should induce the development of differential cell populations with similar GS60 vs GS90 distributions as in our networks. This could be tested in rodents with paradigms that differentiate between reference frames - with paradigms possibly similar to Gobbo et al. (2026) - or in humans with congenitally blind participants as potential testing groups for egocentric navigation. Toy models explicitly encoding square vs hexagonal grid unit types can be a potential way of investigating why one FoR favors one type of representation over the other during path-integration and how a switch between these two different FoRs can have an effect on the encoding grid units. The framework developed by Shani & Dayan (2026) might be useful in testing such switches.

## 4 Methods

### 4.1 RNN architecture

Both our allocentric and egocentric RNNs share the same architecture and traverse a square environment (of length *L*) through paths of a finite number of steps (*T*), similar to previous work (Banino et al., 2018; Sorscher et al., 2023; and Cueva & Wei, 2018). The agent starts at *z*(0) = [*x*(0), *y*(0)]^⊤^ ∈ [− *L*/2, *L*/2] × [− *L*/2, *L*/2] and subsequently makes a trajectory through positions *z*(0) → *z*(1) → … → *z*(*T*). Alternatively, this path can be described with a starting location *z*(0) and a sequence of directions taken θ(*t*) ∈ [− π, π], along with their speed *v*(*t*) ∈ [0, ∞), such that

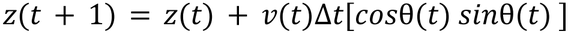

for small Δ*t* ∈ *R*^+^; see Fig.1A. Consistent with past studies (Banino et al., 2018; Sorscher et al., 2023; Cueva & Wei, 2018), path-integration is defined as the correct updating of *z*(*t* + 1) from *u*(*t*) = [θ(*t*), *v*(*t*)]^⊤^.

Sorscher et al., 2023 utilized the following architecture (see Fig. 1C): The inputs *u*(*t*) are projected, via weights *W^in^* ∈ *R*^*n_G_*×2^, into a recurrent layer of *n_G_* units. Connectivity in the recurrent layer is set by weights *W^rec^* ∈ *R*^*n_G_*×*n_G_*^. The units in the recurrent layer activate the *n_P_* output units, via weights *W^out^* ∈ *R*^*n_P_*×*n_G_*^. The RNN model updates in the following manner:

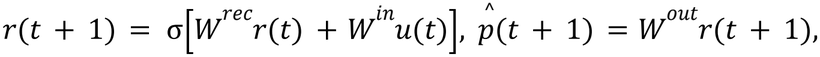

where *r*(*t*) ∈ *R*^*n_G_*^ and *p̂*(*t*) ∈ *R*^*n_P_*^ are activations of the recurrent and output units at time *t*, respectively. σ(·) is the activation function.

The RNN model is trained by comparing the output layer activations, *p̂*(*t*), with the “ground truth” activations, *p*(*t*), using cross-entropy loss,

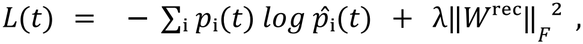

*λ*‖*W^rec^*‖_*F*_^2^ is the weight-decay regularization, which penalizes the *L*_2_ norm of the recurrent weights by the strength λ ∈ *R*^+^. Place fields are defined as a difference-of-Gaussians:

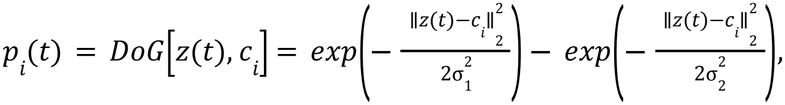

where

where *p_i_*(*t*) is the ground truth activation of output unit *i* at time *t*, *c_i_* ∈ [− *L*/2, *L*/2] × [− *L*/2, *L*/2] is its place field center, and σ_1_ < σ_2_ is the size of its place field.

The initial activation in the recurrent layer is set using the ground truth place-cell activations, *r*(0) = *W^back^p*(0), where *W^back^* ∈ *R*^*n_G_*×*n_P_*^ is a set of weights that is learned. The activations of the output layer are decoded to get the predicted position of the agent. The predicted location of the agent is found by averaging over the centers, *c_i_*, corresponding to the *n_d_* ∈ *N* units in the output layer with the highest activations:

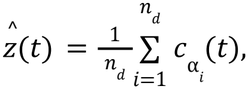

where *α_i_* is the ranked order of the output layer activations, such that,

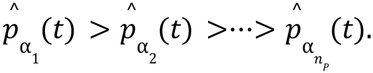

The decoding error is subsequently defined by:

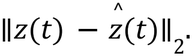

Both the networks share the same parameter as below:

Model and training parameters.

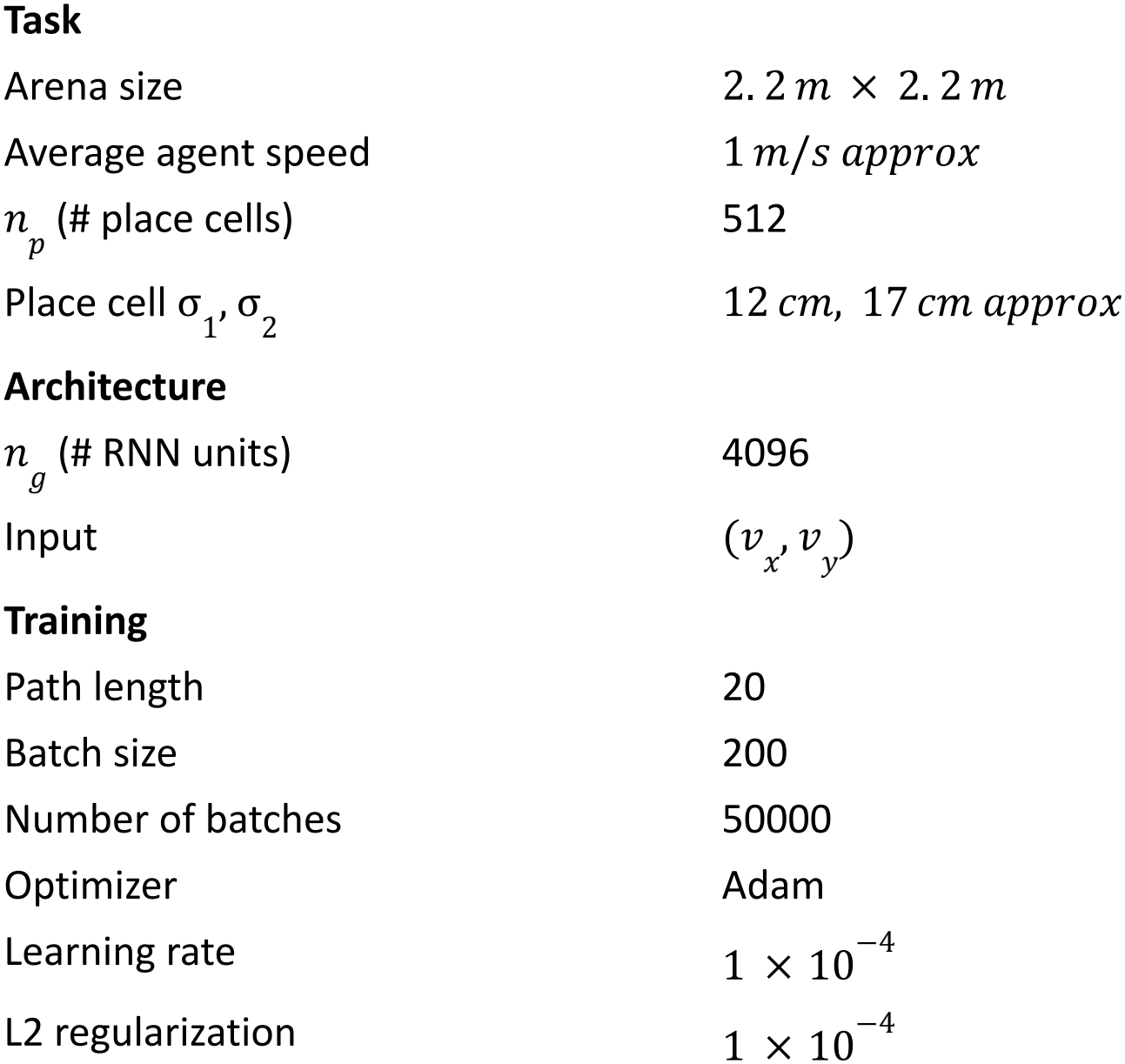

|  |  |
|---|---|
| **Task** |  |
| Arena size | 2. 2 *m* × 2. 2 *m* |
| Average agent speed | 1 *m/s approx* |
| *n*<sub>*p*</sub> (# place cells) | 512 |
| Place cell σ<sub>1</sub>, σ<sub>2</sub> | 12 *cm*, 17 *cm approx* |
| **Architecture** |  |
| *n*<sub>*g*</sub> (# RNN units) | 4096 |
| Input | (*v*<sub>*x*</sub>, *v*<sub>*y*</sub>) |
| **Training** |  |
| Path length | 20 |
| Batch size | 200 |
| Number of batches | 50000 |
| Optimizer | Adam |
| Learning rate | 1 × 10<sup>−4</sup> |
| L2 regularization | 1 × 10<sup>−4</sup> |

### 4.2 Analysis of spatial autocorrelograms

Autocorrelograms were based on Pearson’s product-moment correlation coefficient. The autocorrelation between the fields with spatial lags of τ_*x*_ and τ_*y*_ are given by:

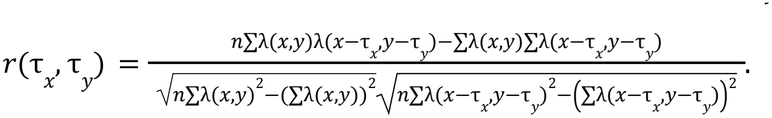

λ(*x*, *y*) denotes the average rate of a cell at location (*x*, *y*). Gridness scores were determined (as described in the section above) by selecting a ring around the center of the autocorrelogram containing the six closest fields.

### 4.3 Grid score 60 (GS60) and grid score 90 (GS90) calculation

Grid scores were calculated similarly to Banino et al. (2018). To compute the occupancy normalized spatial rate maps, we binned the agent’s position in 20 by 20 bins and divided the total activity in each bin by the number of times the bin was visited. A circular sample of the spatial autocorrelogram (SAC) of the spatial ratemaps was rotated in steps of 30° and a correlation value was calculated between this rotated ratemap and the original one. Grid score 60 (GS60) was calculated as the difference between the mean of the correlation values at the expected peaks of 60° and 120°, and the mean of the correlation values at the expected troughs of 30°, 90° and 150°.

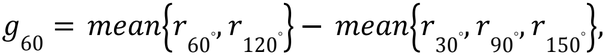

where *r_α_* denotes the correlation between the autocorrelogram ring and the same ring rotated by α degrees.

To measure the grid score 90 (GS90), we calculated the difference between the correlation value at the expected peak of 90° and the average of the correlation values at the expected troughs of 45° and 135°.

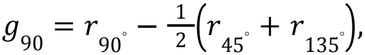

The GS60 and GS90 of the top 10% cells (or k% cells) were calculated by selecting the top 10% cells and then averaging their scores such that we had a single average of each of the runs. After that a grand average across all the independently trained networks was performed.

### 4.4 Orientation and spacing calculations of model and rodent data

Orientation and spacing distributions were analysed separately for GS60 and GS90. Records were retained when the corresponding grid score exceeded the threshold of 0.3. Within each symmetry, both metrics used the same records. Orientations were expressed modulo 60° or 90°, respectively, and compared using the circular two-sample Kuiper statistic. Spacing distributions were compared using the two-sample Kolmogorov-Smirnov statistic. Model empirical cumulative distributions were averaged with equal weighting across runs, and complete runs were permuted between network groups, preserving within-run dependence. Each network contributed 10 runs.

Chen et al. (2016) mice data analyses included qualifying cells (threshold>0.3; 200 Light and 4 Dark cell-session records for GS60; 42 Light and 74 Dark records for GS90; drawn from two mice in the square environment). Permutations reassigned condition labels to individual records while preserving group sizes. These calculations assumed independent, unpaired observations and did not account for overlapping cell identities, shared recording sessions or animals, or possible neuronal resampling across days. The p values obtained from the mice neural recordings therefore do not constitute animal-level inference. The small sample size of the Dark GS60 qualifying cells limits power.

All comparisons used 19,999 Monte Carlo permutations. Unadjusted p values were calculated as (b + 1)/(19,999 + 1), where b counted permuted statistics at least as large as the observed statistic. Both GS90 orientations and spacings of our model comparisons reached the minimum reportable value of 5 × 10-5.

## Acknowledgments

We thank the authors of the Chen et al. (2016) study for sharing their data with us; This research was supported by the European Research Council (ERC) CoG grant ATCOM (101125658) awarded to RB.

## EgoNet preferentially develops more square grid units when selected through an absolute threshold

Our model prediction, that EgoNet preferentially develops square grid units, remains unchanged upon implementing an absolute cutoff threshold of 0.4 for both the GS60 and GS90 units. Suprathreshold units had higher GS60 scores in AlloNet than EgoNet (AlloNet mean GS60: 0.754 EgoNet mean: 0.623; t(9) = 13.85, p = 2.25 × 10^-7^), whereas suprathreshold GS90 scores were higher in EgoNet (mean GS90: 0.707) than AlloNet (mean GS90: 0.586; t(9) = -14.99, p = 1.13 × 10^-7^). Consistent with these differences, AlloNet contained substantially more units exceeding the GS60 > 0.4 criterion than EgoNet (1,526.9 vs. 328.2 units per run; t(9) = 27.05, p = 6.24 × 10^-10^), whereas EgoNet contained more units exceeding the GS90 > 0.4 criterion (849.3 vs. 750.6 units per run; t(9) = -3.10, p = 0.0127; n = 10 paired runs).

**Fig S1:**
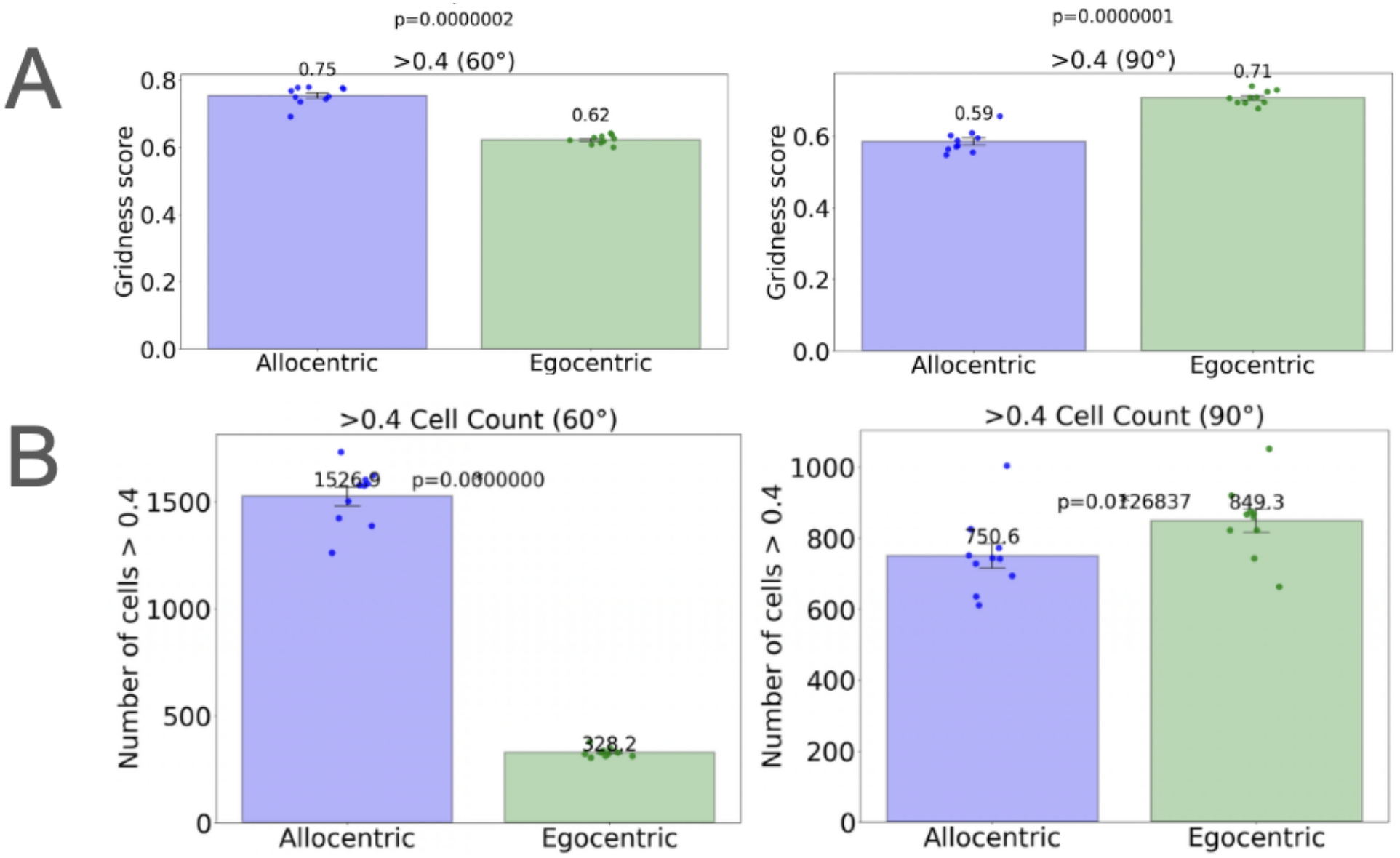
**(A)** The average grid scores (left: GS60; right: GS90) of AlloNet and EgoNet, for the units over the cut-off threshold of 0.4. Individual points represent different runs. **(B)** The average count of cells (left: hexagonal grid cells; right: square grid cells) of AlloNet and EgoNet, for the units over the cut-off threshold of 0.4. Individual points represent different runs.

## EgoNet develops more square grid coding units in a circular environment

When trained and tested in a circular environment (with diameter 2.2 m), AlloNet and EgoNet developed comparable hexagonal grid units (AlloNet mean GS60: 0.833; EgoNet mean GS60: 0.836; Fig. S2B), whereas EgoNet developed stronger square grid units (AlloNet mean GS90: 0.873; EgoNet mean GS90: 1.185; Fig. S2B), resulting in a significant model × grid type interaction (F₁,₁₈ = 114.05, P < 0.001, ω² = 0.850; repeated-measures ANOVA). These results are consistent with our analysis of the Chen et al. (2016) rodent data in a circular environment, where we also see an attenuation of the grid scores (GS60 and GS90) both in light and dark.

**Fig S2:**
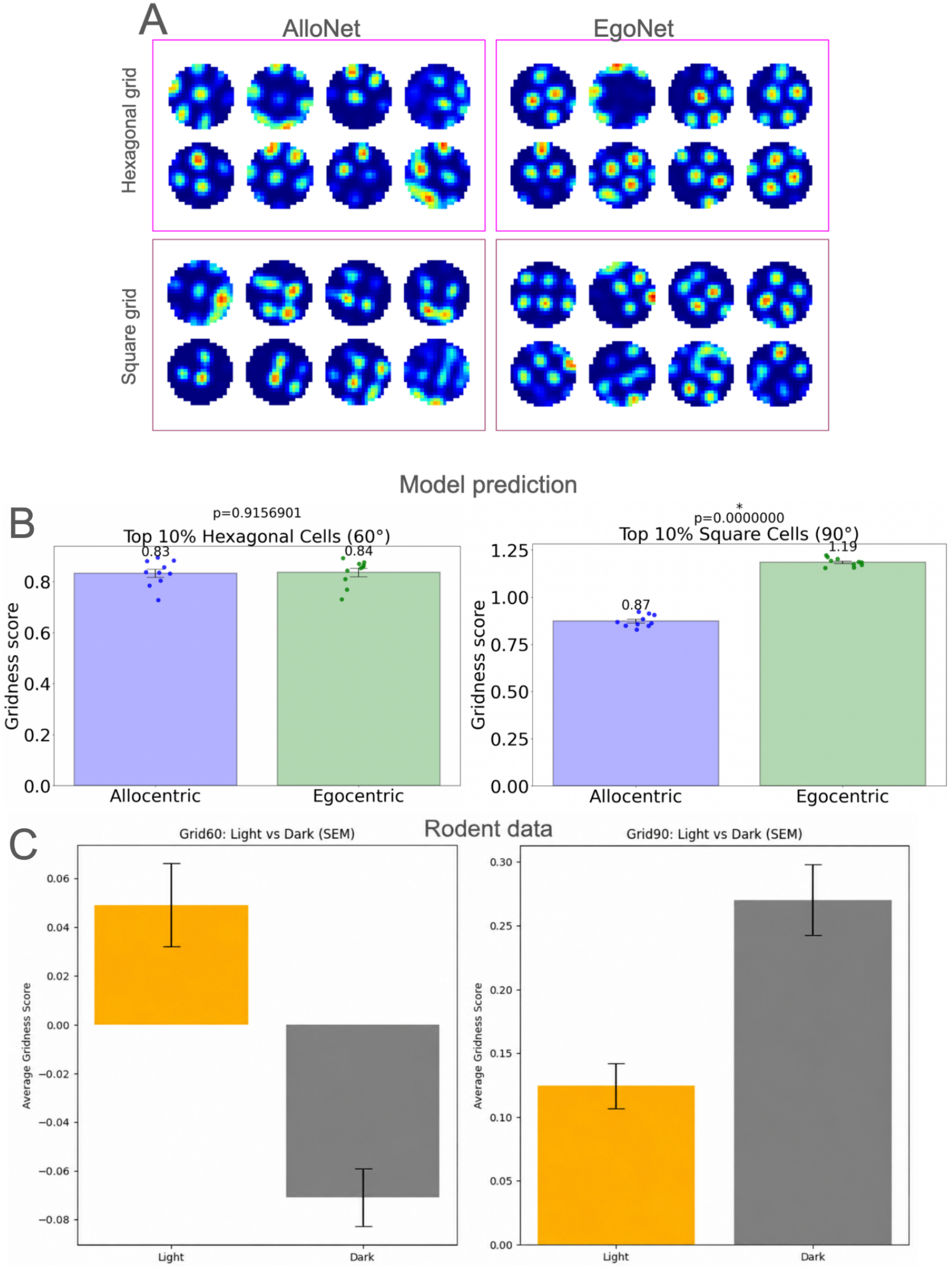
Results from circular environment. **(A)** Representative grid (top) and square cells (bottom) of AlloNet (left) and EgoNet (right) **(B)** Model predictions: The average grid scores (right: GS60; left: GS90) of AlloNet and EgoNet, for the top 10% of the distributions. Individual points represent different runs. **(C)** Validation in biological data of Chen et al. (2016): The average grid scores (top: GS60; bottom: GS90) for cells recorded in light and dark.

## EgoNet develops a bimodal distribution of directionally tuned units

Head direction (HD) cells are another functional class of neurons with orientation-specific firing which are invariant to location (Taube et al., 1990a, 1990b; Taube, 1998). We therefore also explored the extent to which directionally tuned units akin to HD cells (or movement direction cells; Brandon et al., 2011; Raudies et al., 2014; as our model does not differentiate between the two) were represented in AlloNet and EgoNet. Both models give rise to units with tuning to the heading direction (Fig S3A). Classically, HD cell populations represent allocentric orientations via a homogeneous distribution of preferred angles (Taube, 1998). Preferred-angle distributions for these directionally tuned units differed markedly between networks (Watson U^2^=5.50, exact whole-record permutation test, P=1.08×10^-5^). Although the directionally tuned units in AlloNet exhibited preferential spanning the whole range, we note a 6-fold bias for the top directionally tuned units (ΔH_6_=0.289, 95% CI, 0.251-0.326; P=1.08×10^-5^; Fig. S3B; see Supplementary Methods). In contrast, EgoNet shows a strong third harmonic structure with the directionally tuned cells preferentially clustered around the Northwest and Southwest sectors ( ΔH_3_=-0.199, 95% CI, -0.232 to -0.166; P=1.08×10^-5^; Fig. S3B). While the mechanistic origins of these divergences remain an open question, we suggest that the EgoNet may leverage these specifically tuned HD units alongside idiothetic cues to compensate for the absence of global allocentric information.

**Fig S3:**
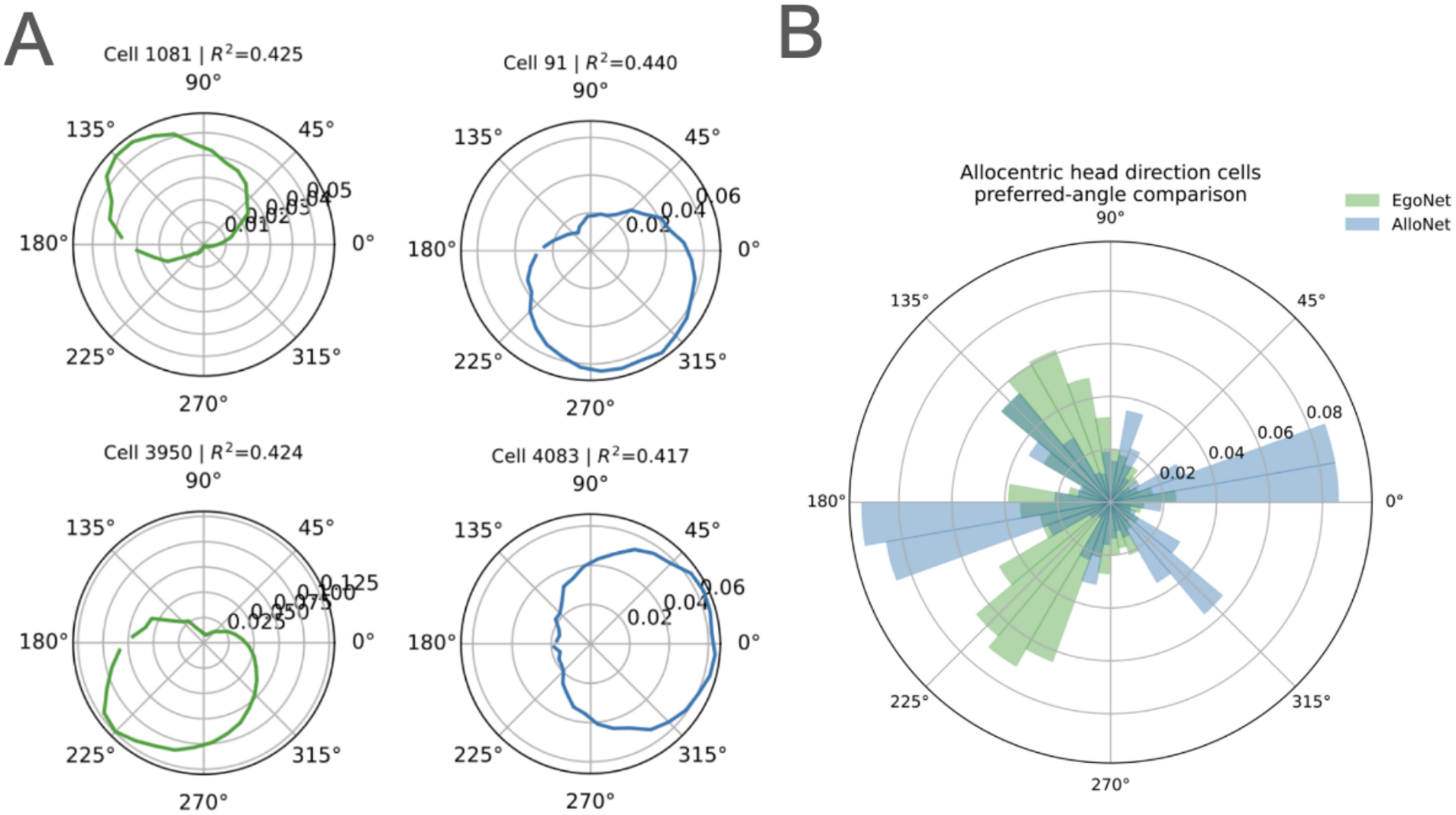
Head direction cells in the networks. **(A)** Representative directional tunings of HD-like units from EgoNet (left, green) and AlloNet (right, blue) **(B)** Population directional tuning of the top 0.5% (approx) HD-like units in the two networks

## EgoNet preferentially develops more environmental axes-aligned GS90 units in the square environment

As mentioned in the main text, across 10 runs per network, EgoNet showed greater GS90 environmental-axis alignment in the square environment than AlloNet (alignment index: EgoNet, 0.731; AlloNet, 0.161; difference = 0.570, p = 5 × 10^-5^; Monte Carlo whole-seed permutation test; Fig S4).

**Fig S4:**
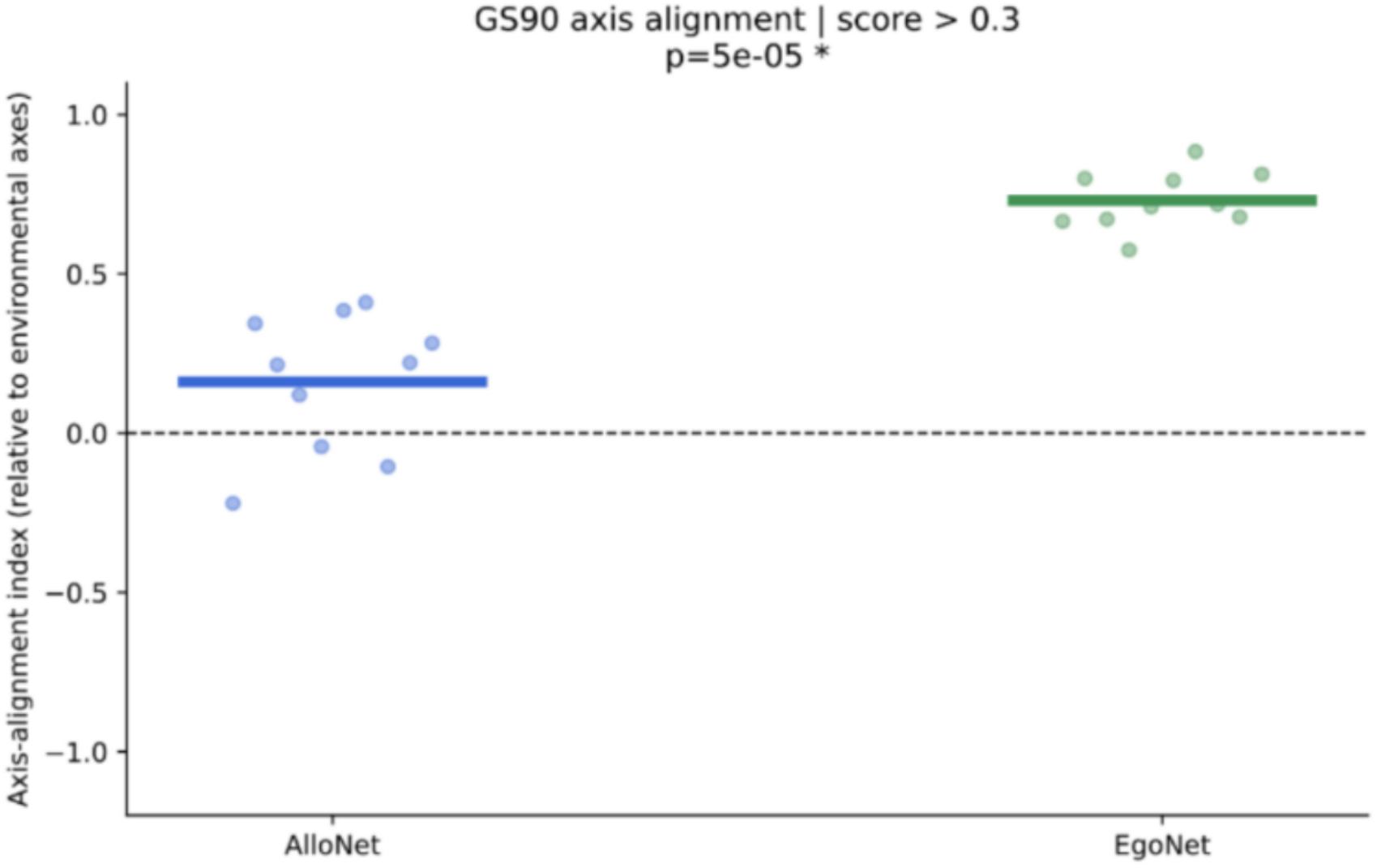
Axis-alignment relative to the square environment for AlloNet and EgoNet.

## No square grid unit axis-alignment found in the circular environment

Across 10 runs per network in the circular environment, neither network showed evidence of positive alignment to 0° reference (one-sided rotation tests: EgoNet, p = 0.99985; AlloNet, p = 0.5124) although EgoNet exhibited a more negative GS90 alignment index relative to the 0° reference than AlloNet (-0.122 versus -0.004; Δ = -0.119, P = 1.5 × 10^-4^; whole-seed permutation test; Fig S5A). This is consistent with the fact that the circular environment was devoid of any axial cues.

Both GS60 and GS90 orientation distributions differed between networks (Kuiper V = 0.756 and 0.256, respectively; Fig S5B-C), as did their spacing distributions (Kolmogorov-Smirnov D = 0.454 and 0.213, respectively; all p = 5 × 10^-5^; whole-seed permutation tests; Fig S5D-E). Thus a reason for development of increased hexagonal grid units in EgoNet (Fig. S2B) in the circular environment might be due to the lack of any environmental axial anchors for the square grid units to hinge onto.

**Fig S5:**
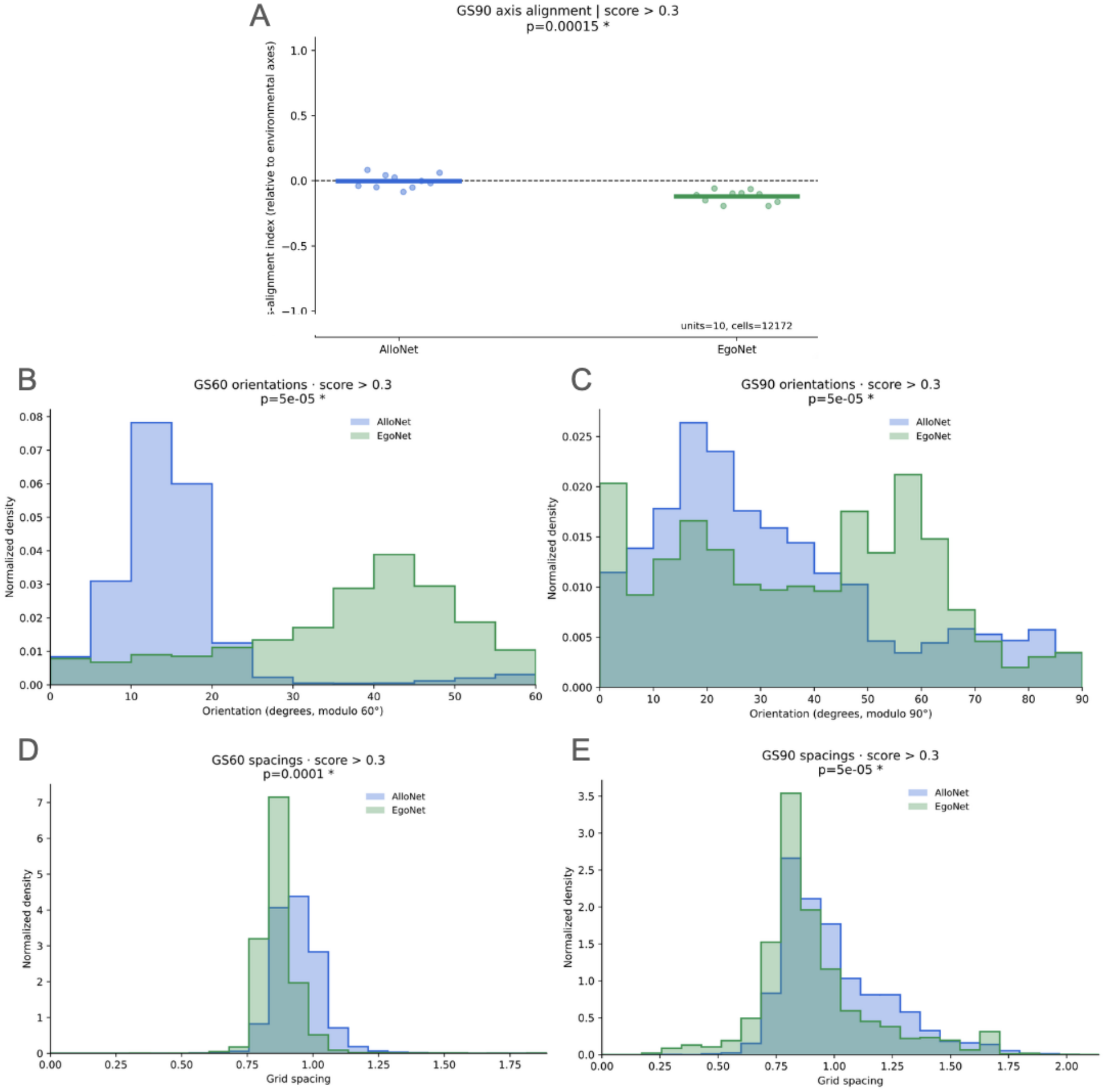
**(A)** Axis-alignment relative to environment for AlloNet and EgoNet in circular arena. **(B)** Distribution of hexagonal grid unit orientations; **(C)** Distribution of square grid unit orientations; **(D)** Distribution of hexagonal grid unit spacings; **(E)** Distribution of square grid unit spacings

## Lesioning of the hexagonal and square grid cells in the circular environment

We applied the same matched-count lesion analysis to networks trained in the circular environment, targeting equal percentages of the highest-scoring units ranked independently by GS60 or GS90 and comparing each lesion with lesions of random units of equal counts within the same network. Neither GS60 nor GS90 targeting produced a significant AlloNet-EgoNet difference in targeted-random decoding error at any sampled lesion percentage from 0.1% to 35%. The interaction between network type and targeted unit class was also nonsignificant at every sampled percentage (two-sided Welch t-tests across 10 independently trained networks per condition; Benjamini-Hochberg correction across 26 × 3 tests; all adjusted p ≥ 0.0938). Thus, this analysis did not detect differential sensitivity of AlloNet and EgoNet to GS60 or GS90 targeted lesions in the circular environment.

**Fig S6:**
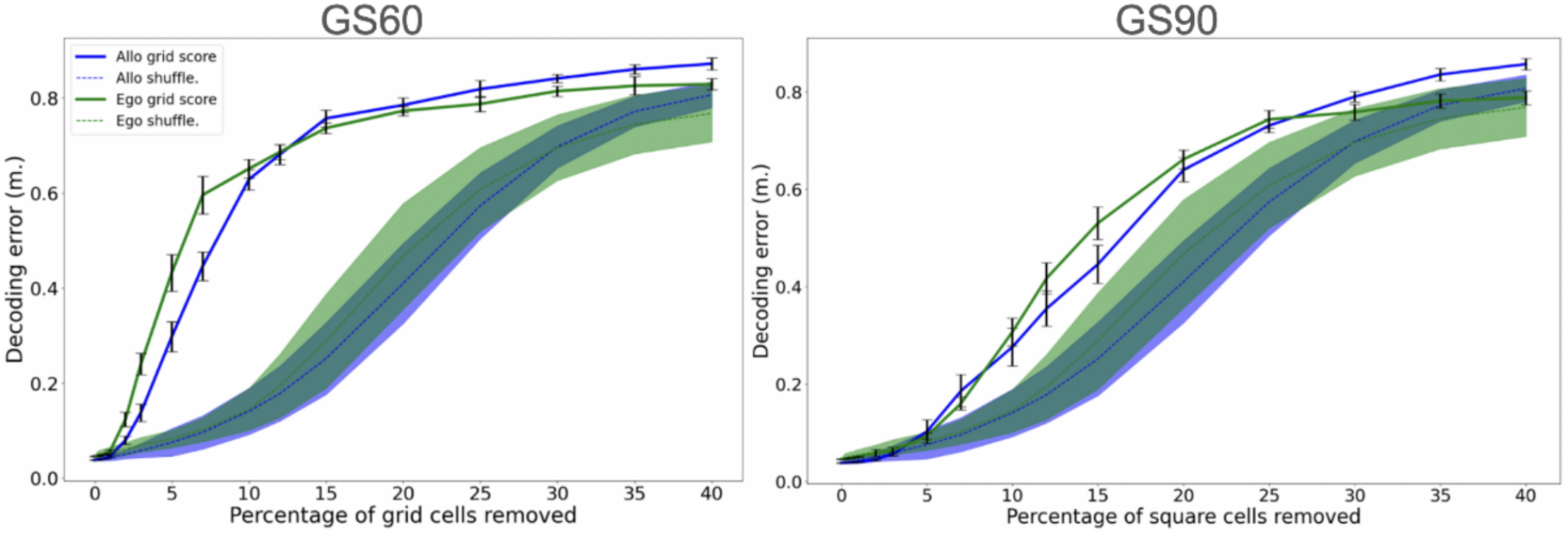
Lesioning of top k percentage of units from the ranked GS60 (left) and GS90 (right) units of both AlloNet and EgoNet (count-matched) plotted against lesioning of random units (count-matched, shuffled 10 times).

## Mice GS60 orientations and spacings (re-analysis of Chen et al., 2016 dataset)

In rodent dataset of Chen et al. (2016), no significant differences were detected in GS60 orientations (V = 0.435, p = 0.8493; Fig S7, left) or spacings (D = 0.375, p = 0.5361; Fig S7, right). Inference from rodent neural data was limited by the small number of qualifying Dark GS60 records and dependence among observations.

**Fig S7:**
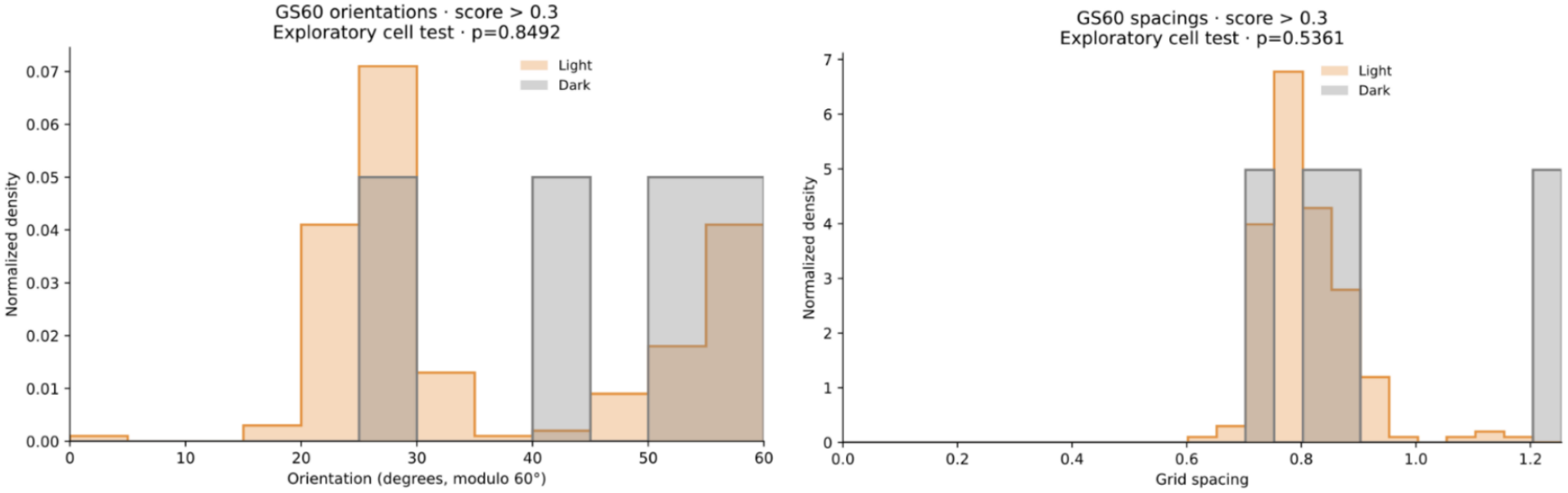
In mice dataset of Chen et al. (2016) - distribution of GS60 orientations (left) and spacings (right) in light and dark conditions.

## Input heading directions

The input heading directions of AlloNet and EgoNet in allocentric frame (for EgoNet this is reconstructed from turning directions).

**Fig S8:**
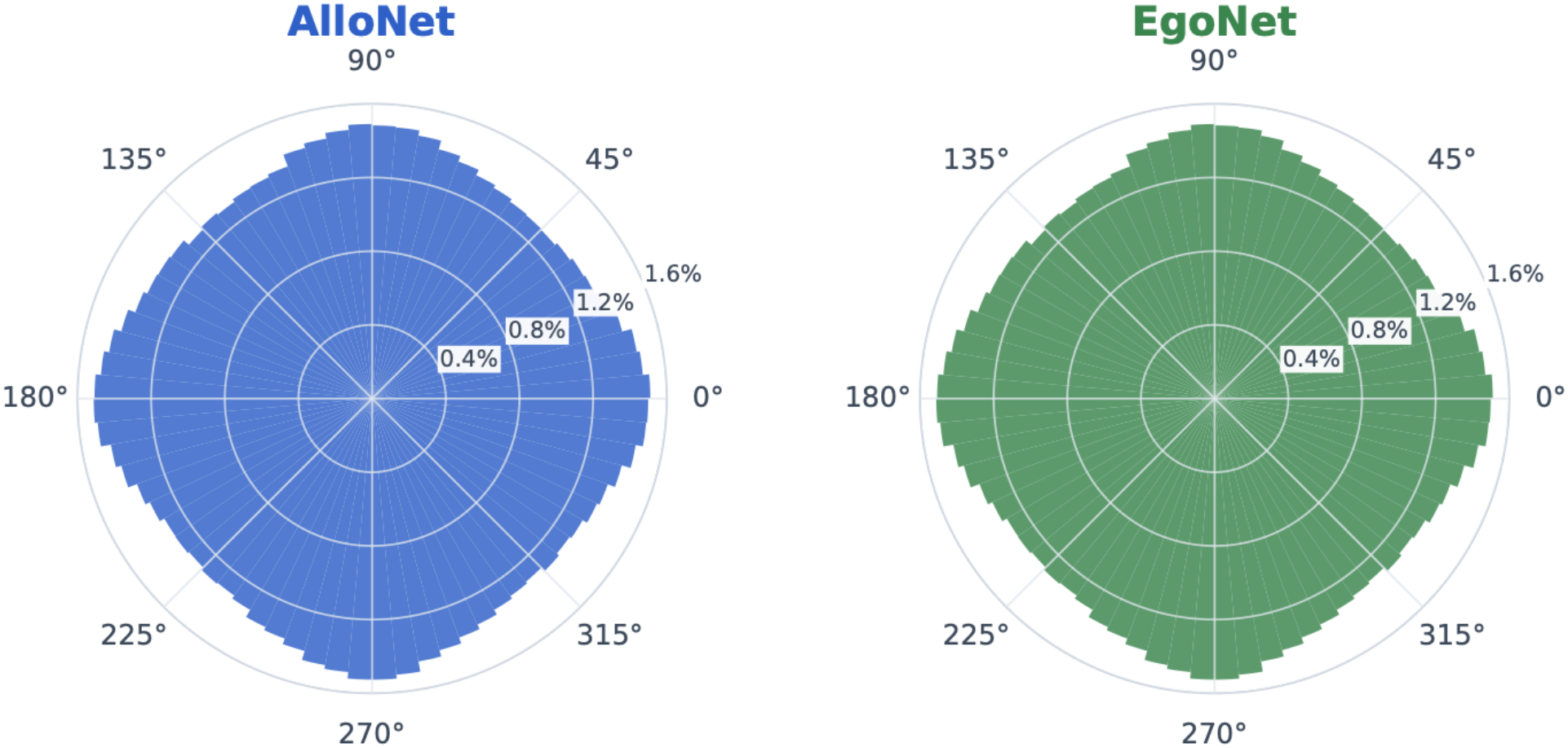
Input heading directions of AlloNet and EgoNet.

## Methods

### Classification of head direction cells

Head direction is the heading direction of the agent (synonymous with movement direction in our case), which is calculated from the allocentric 0° or east. Different head direction cells have a preferred tuning curve for different heading direction angles and thus track the orientation of the agent and are location-invariant. For classifying head direction cells, we performed circular-linear regression. We first divided the heading direction angle into its sine and cosine components. Then we performed least square regression on these sine and cosine components (plus a bias term) where these components predicted the activity of a cell:

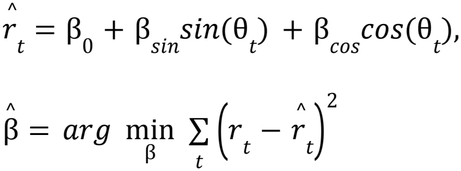

We then calculated an *R*^2^ value (the proportion of variance in activity explained by the sine and cosine components) and classified the cells with the top 200 *R*^2^ scores (of each run) as head direction cells.

### Analysis of Chen et al. (2016) data

Gridness scores were analysed using a linear mixed-effects model with gridness metric (60° or 90°), illumination condition (Light or Dark), and their interaction as fixed effects, and cell identity as a random intercept. Model parameters were estimated by maximum likelihood. We tested the effect of illumination condition separately for GS60 and GS90 gridness. Tests were two-sided.

